# Changes in leg kinematics follow rather than initiate sharp turns in freely walking *Drosophila*

**DOI:** 10.64898/2026.12.17.774919

**Authors:** Marcello Codianni, Israel Ghambi, Chanwoo Chun, Menglin Niu, Vikas Bhandawat

## Abstract

Turning is classically viewed as an asymmetric variant of forward walking in which altered gait and leg kinematics drive changes in body orientation. However, terrestrial turns involve coordinated shifts in both travel direction and body heading, and the dynamic relationship between these variables, as well as the precise onset of a turn, remains poorly defined. Without pinpointing turn initiation, it is difficult to separate the biomechanical adjustments that initiate a maneuver from those that arise secondarily. Here, we developed a high-speed tracking system to simultaneously resolve body trajectory, orientation, and six-legged kinematics in freely walking *Drosophila*. We show that travel direction shifts more rapidly and discontinuously than body heading, which realigns over subsequent steps. Despite these distinct temporal dynamics, step-by-step changes in travel direction and heading are strongly correlated, pointing to a shared underlying force. Unexpectedly, flies preserve a canonical tripod gait throughout most turns, exhibiting no pre-turn changes in footfall placement or stance trajectories. Instead, classic turning asymmetries emerge only after trajectory deviation begins, and rigid-body geometry accurately predicts differences in inside- versus outside-leg excursion. Together, our findings establish a force-driven model of terrestrial turning in which altered force production initiates the turn, whereas kinematic asymmetries emerge secondarily from the evolving mechanics of the maneuver.

## Introduction

Turning is a fundamental component of animal locomotion. Animals rarely move along perfectly straight trajectories: during exploration, navigation, pursuit, and avoidance, they continually redirect their movement. A conventional way to think about turning comes from wheeled vehicles. A car turns by first changing its wheel orientation, redirecting the forces exerted against the ground and progressively changing the direction in which the vehicle travels. In this view, changes in body orientation and direction of travel are closely coupled, and a turn follows relatively smoothly from a change in the geometry of ground contact. Legged animals, however, are not constrained to turn in this manner. Their discrete contacts with the ground allow forces to vary from step to step and potentially enable the direction of movement to change without an equivalent or simultaneous rotation of the body. Understanding such maneuvers therefore requires resolving how individual steps redirect the animal and how these step-by-step changes ultimately generate a turn.

A turn consists of at least two distinct changes: a change in the direction of travel (travel direction) and a change in the orientation of the body (heading)[1]. During straight walking, the heading and travel direction are the same. During turning, both the heading and travel directions must change, but these changes are not necessarily synchronized. Change in travel direction is determined by forces acting perpendicular to the current direction of travel (F_⊥_). Changes in heading require torques to rotate the body. Whether heading and travel are synchronized will depend on the mass of the animal, the axis of rotation, and the moment arm, as well as the moment of inertia. In flies, the change in travel direction and change in heading are not synchronized[2]. However, how these two changes unfold has not been studied, as most recent studies have focused on changes in heading[3, 4].

Much of the work aimed at understanding changes in heading has arrived at the conclusion that turning involves smooth, continuous changes, much akin to how a car executes its turn[3]. In this view, turning is an asymmetric version of forward walking, in which the outside legs travel farther than the inside legs. Thus, analysis has focused on changes in step length[5-11], step frequency[12, 13], and other kinematic changes that can produce this asymmetry[14-18]. A related mechanism is a change in gait. If the leg on one side takes longer to travel the same distance, it would result in a change in gait. These studies have several limitations. The first limitation, the one already mentioned, is that these studies focus exclusively on changes in heading. Second, much of the analysis focuses on dividing trajectories into straight walking and turning steps and analyzed leg kinematics at the level of single steps. This method does not provide insight into how changes in heading and travel direction in multiple consecutive steps produce the overall change in the travel direction and heading of the fly. Finally, to understand turning, we must understand how turning forces and torques are generated.

Here, we examine the step-by-step organization and mechanics of sharp turns in freely walking *Drosophila*. Using high-speed tracking of body position, body orientation, and individual leg positions, we separate changes in travel direction from changes in heading and determine how each evolves during a turn. We then ask whether flies reorganize their gait during these maneuvers, how individual tripod steps contribute to the eventual turning direction, and whether changes in leg placement precede turn initiation. Finally, we use a simple mechanical model to ask whether the observed changes in leg kinematics are sufficient to account for the forces required to turn. Together, these analyses provide a step-resolved view of turning that differs from the conventional picture of smooth steering and separates the kinematic changes that accompany a turn from those that may generate it.

## Results

### RAFTS: A System for Precise Locomotion Tracking in Flies

To collect high-resolution walking data, flies walking in a large, circular arena 30 cm in diameter and are tracked by a camera in real time (Fig. 1A). Details of the hardware and control algorithms are described in Fig. 1-S1 and Fig. 1-S2, respectively, as well as in the methods. The fly is constrained to walk because it is placed between two plexiglass plates. A camera and a 780 nm LED to illuminate the fly are mounted on a gantry. The camera follows the fly by estimating its center of mass with a YOLO object-detection network in each frame and moving the gantry to keep the center of mass near the center of the frame. The fly is tracked at 480 frames/second, a frame rate more than adequate to quantify a fly’s locomotion. We will refer to this behavioral arena as the **r**eal-time **a**utomated **f**ly **t**racking and **s**timulation system (RAFTS). RAFTS can also be used to optogenetically stimulate the fly (**SVideo 1**), although this capability is not being employed in the current study. In this study, the data are the 2-D positions of the fly (**Fig. 1B**), and the positions of the leg tip (**Fig. 1C**).

**Figure 1.**
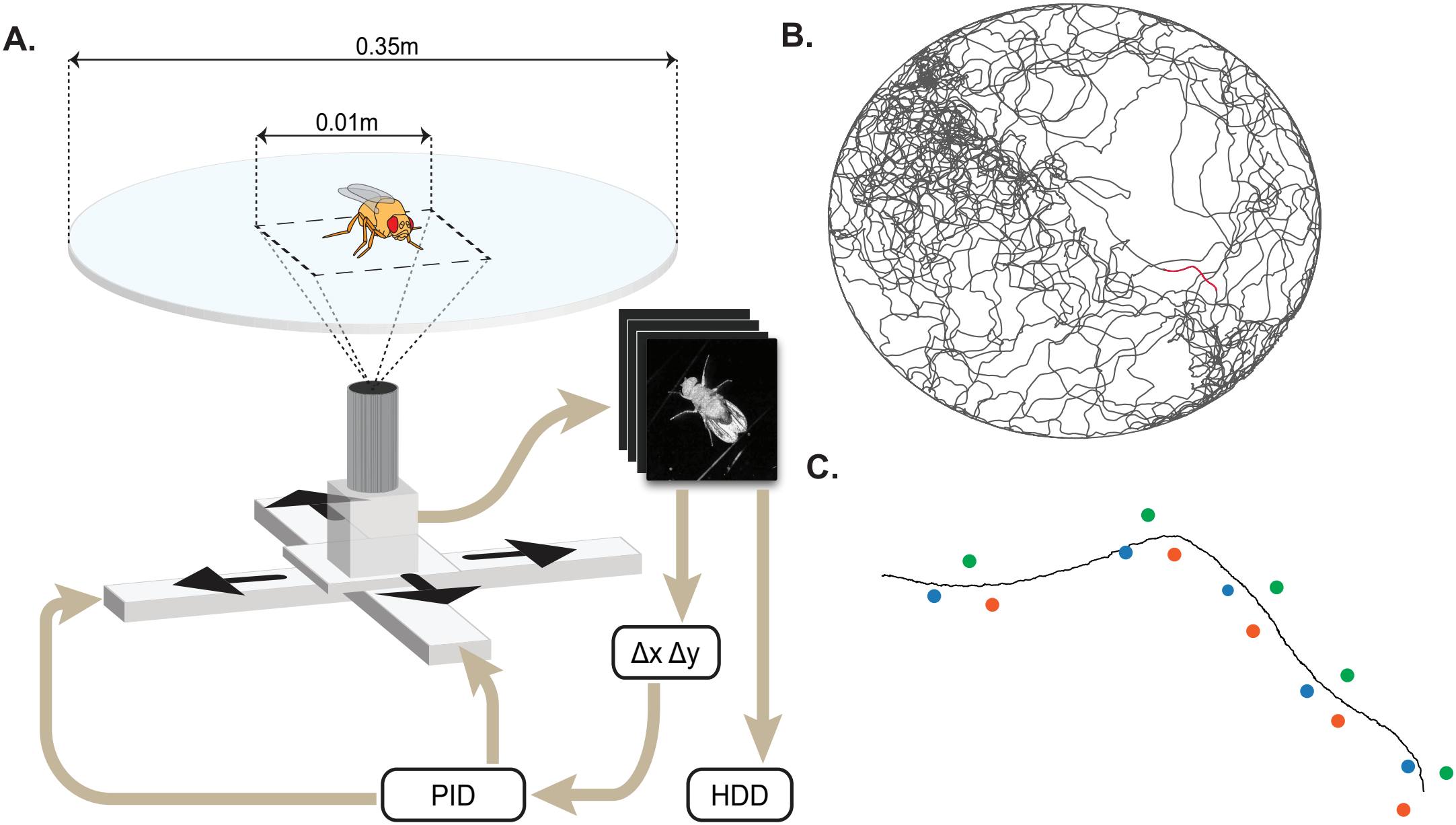
RAFTS enables continuous tracking of freely walking flies during sharp turns A. A schematic of the RAFTS arena. Freely walking Drosophila were recorded in a circular arena (30 cm diameter) with a high-speed camera (480 fps) mounted on a motorized x–y stage. Frame-by-frame displacements of the fly’s centroid (Δx, Δy) were computed and passed to a PID controller, which translated the stage to keep the animal centered within a 0.01 m field of view while frames were streamed to disk. This closed-loop tracking yields continuous, high-magnification video of body and leg kinematics anywhere in the arena. **B**. Body centroid (COM) trajectory from a single fly. Sharp turns were identified as segments in which the direction of travel computed from the smoothed COM trajectory, changed by more than 36° within 300 ms, and was preceded and followed by straight segments. One such turn is highlighted in red. **C**.The turn highlighted in (B), shown at expanded scale. The black line is the smoothed COM track. Overlaid markers indicate stance onsets of the three legs of the left tripod (blue, L1; green, R2; red, L3), illustrating how the tripod’s steps are distributed across the change in heading.

### Travel direction changes precede changes in heading during sharp turns

There are two differences between our work and previous work on turning. First, previous work on turning in walking *Drosophila* focused on changes in the body orientation[3, 4]. Turns can be defined by changes in path curvature, travel direction, and body orientation. We found that changes in curvature strongly depend on the fly’s speed (**Fig. 2-S1**). Therefore, we focused on changes in travel direction and heading in this study (**Fig. 2A**). Our approach is analogous to earlier work in cockroaches[1]. Second, previous studies did not explicitly identify turn initiation and therefore could not determine which biomechanical changes precede the turn and which arise because of it. In this study, we focused on sharp turns. To identify these events, we selected epochs in which flies changed their travel direction by more than 36° (π/5) within 300 ms and further restricted the analysis to turns preceded and followed by at least 1 s of straight walking (Methods). This approach allowed us to align turns to their initiation and examine the biomechanical changes associated with the onset and subsequent evolution of the turn. In all, we analyzed 325 turns from 39 flies (Methods, **Svideo 2**). The example of one turn is shown in Fig. 1B; **Fig. 2** shows another turn marked on a track (**Fig. 2B**). The footprint of each stance leg is shown in **Fig. 2C** and the gait map in **Fig. 2D**. The speed (top panel), travel direction and heading (middle panel), and the angular velocity for both heading and travel (bottom panel) as a function of time for one turn are shown in **Fig. 2E**. As the fly turns, the travel direction changes faster than the heading. Moreover, unlike a car smoothly making a turn, the change in travel is irregular and can have epochs in which the turn appears to be in a direction opposite to the eventual turning direction (**Fig. 2E, bottom panel**).

**Figure 2.**
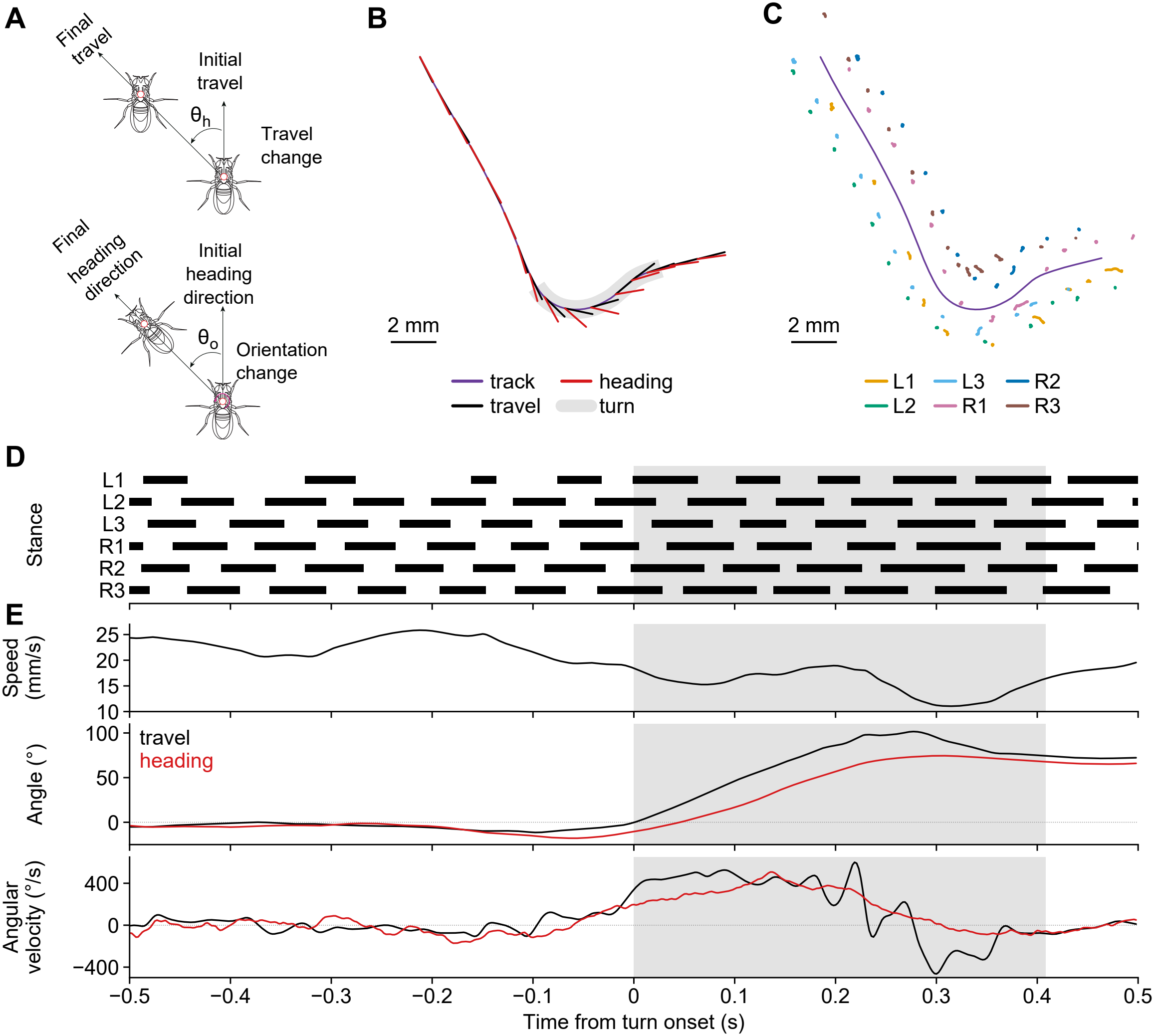
Example sharp turn shows that travel direction changes more rapidly and discontinuously than body heading during sharp turns. **A**. How the turn angles are defined. Travel change (T) is the angle between the initial and final direction of travel. Orientation change or heading change (H) is the angle between the initial and final heading (the direction of the body axis). **B**. Trajectory of an example sharp turn. The purple line is the body track. The black and red segments show the direction of travel and the heading at points along the track. The grey band marks the turn, from turn onset to turn offset. **C**. Footprints (tarsus positions during stance) for each leg during the same turn, plotted with the body track (purple). **D**. Stance periods (black bars) for each leg, aligned to turn onset. The grey shading marks the turn. **E**. Body speed, the travel (black) and heading (red) angles, and their angular velocities, all for the same turn and on the same time axis as D. Angles are relative to the direction of travel at turn onset.

The patterns observed in the example turn are representative of most turns (**Fig. 3**). Changes in travel direction are highly variable, with periods of sharp directional shifts interspersed with stretches of minimal change (**Fig. 3A**). In contrast, heading changes are smoother and occur with a delay (**Fig. 3B**). This lag is evident when comparing travel and heading changes—travel typically leads, as shown in the plot of travel minus heading change (**Fig. 3C**). There is some decrease in speed during turns as reported previously (ref) (**Fig. 3D)**. The ripples in the average speed trajectory reflects the large change in speed within a step[19, 20]. These ripples are not features of turning; rather they reflect the mechanics of walking[19]. To further understand the relationship between heading changes and changes in travel direction, we examined the difference between changes in heading and travel direction in 50 ms bins. Early in the turn (50-250 ms bins), the direction of travel changes faster (**Fig. 3E** and **F**). Because the fly’s heading and turn directions are the same at the end of the turn, the heading eventually catches up (**Fig. 3E and F**); these differences are statistically significant (**Fig. 3F**). Alongside the manuscript, we have developed a Graphical User Interface for exploring all 325 turns in our dataset.

**Figure 3.**
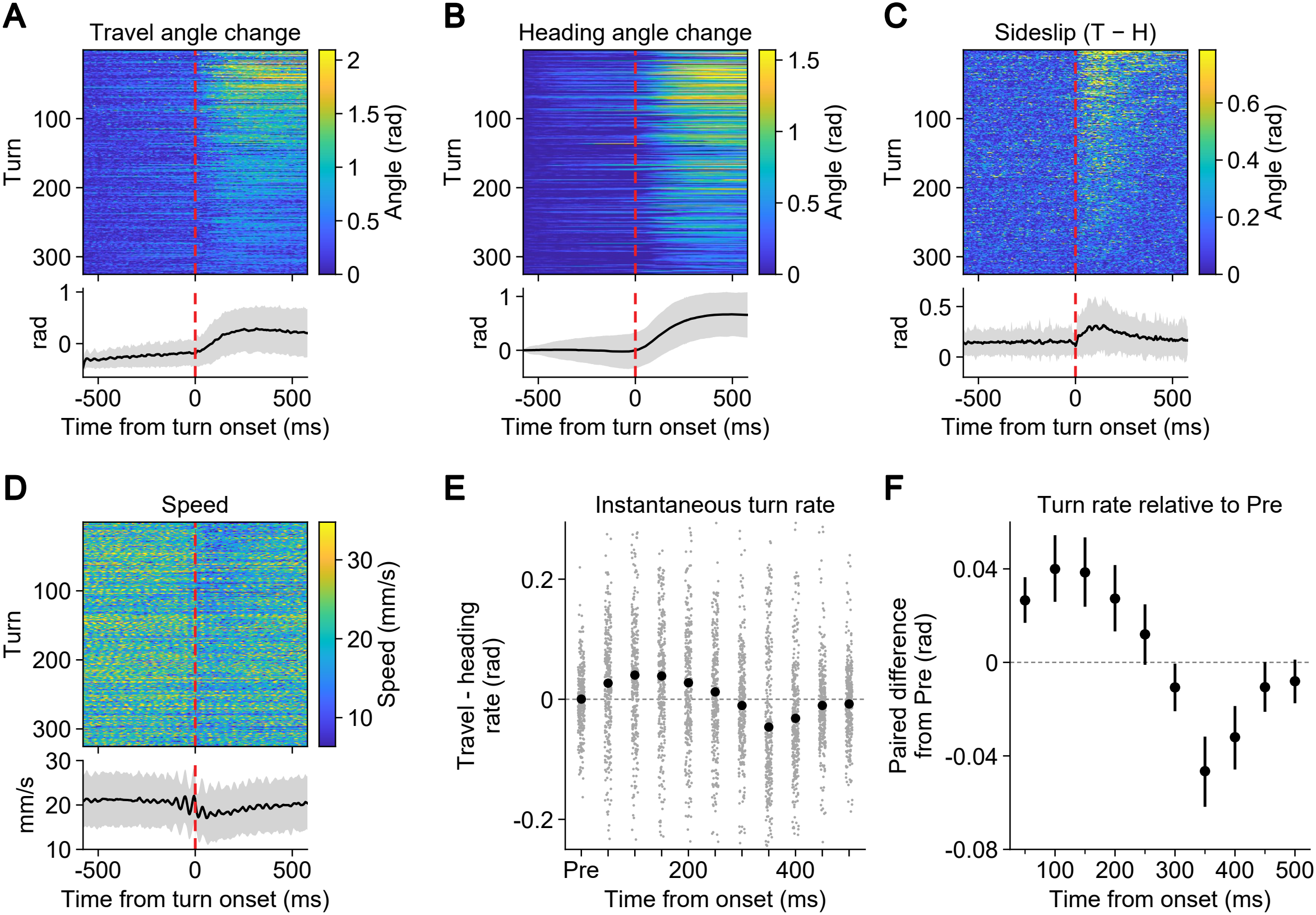
Changes in travel direction preceed changes in heading direction: Sharp turns from 325 trials, aligned to turn onset (red dashed line). Turns are sign-corrected so that all rotations read as positive. Panels A to C show angle magnitude. **A**. Per-turn heatmap of cumulative travel change relative to the window onset of the turn. Each row is one turn. Turns are sorted in descending order of peak absolute travel change, so the sharpest turns appear at the top. **B**. Per-turn heatmap of cumulative heading relative to the window onset of the turn. Comparing the two, travel change is visibly rougher from frame to frame, while heading rotates smoothly. **C**. Per-turn heatmap of the instantaneous difference between travel and heading (sideslip). Unlike A and B this quantity is not referenced to a baseline, since sideslip is meaningful in absolute terms, and it is sorted independently by mean post-onset sideslip. Rows therefore do not correspond to those in A and B. The offset increases after onset and is largest in the turns at the top of the panel, showing that during the turn the direction of travel is displaced from the direction the body is pointed to. **D**. Per-turn heatmap of body speed. Mean speed falls from about 21 mm/s before onset to about 17 mm/s within the first 60 ms of the turn, and then recovers toward its pre-turn level. **E**. Instantaneous turn rate, binned into 50 ms windows from a pre-onset baseline (Pre) out to 500 ms. Grey points are individual turns; black markers are bin means. Positive values indicate the travel is rotating faster than heading; negative values indicate heading is catching up. **F**. Estimation statistics for the rate in E: each POST bin minus the paired Pre baseline, with 95% bootstrap confidence intervals (black). The effect is positive in the early bins, meaning the travel builds its lead first, crosses zero near 250 to 300 ms, and goes negative as the heading rotates faster and closes the gap.

### Coupled changes in heading and travel evolve through a turn

One possibility is that the discontinuity in the change in the travel direction reflects step-by-step dynamics – different numbers of legs on the two sides of the body can lead to discontinuity in the turn direction. To test this idea, we first determined whether the flies walk with a tripod gait during the turn. We measured how similar the gait is to a tripod gait[3, 19] (see methods for details) using a metric called coherence which compares the phase difference between legs to that accepted during a tripod gait. We found that in most steps there is no obvious change in coherence during a turn, implying that the flies continue to use a tripod gait (**Fig. 4A**). In most steps, flies maintained a tripod gait, with little change in coherence during turning (**Fig. 4A, bottom**). However, a minority of steps showed deviations from the tripod gait (Fig. 4A, steps towards the bottom of the graph), resulting in a small but significant decrease in average coherence during turns compared with straight walking (**Fig. 4-S1**).

**Figure 4.**
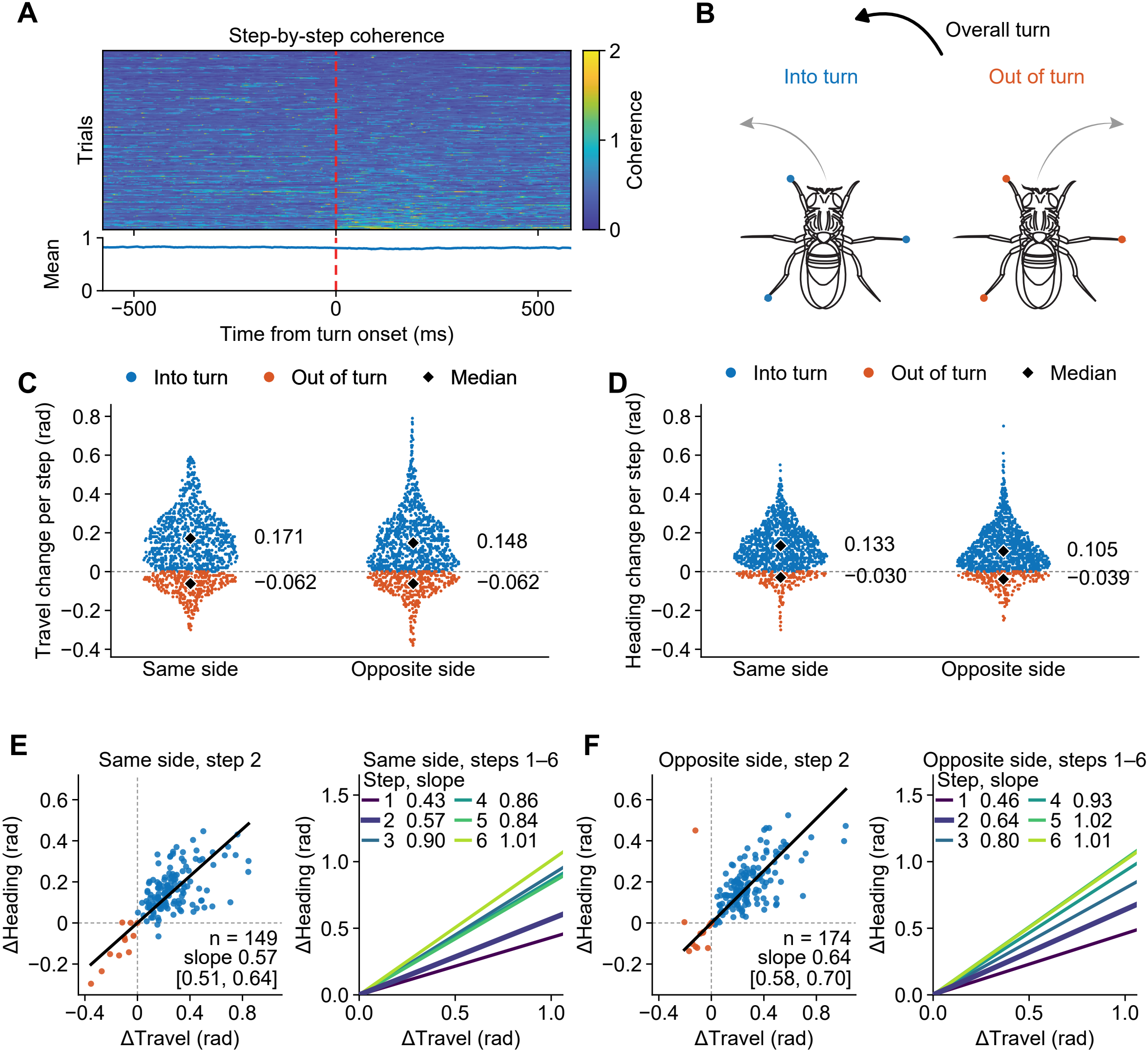
Step-by-step contributions of individual legs to turning. **A**. Step-by-step coherence between leg stepping and turning across all trials, aligned to the turn onset (red dashed line). Each row is one trial; color indicates coherence magnitude. The trace below shows the trial-averaged coherence. **B**. Schematics of a step into the turn (left, blue) and a step out of the turn (right, orange). The black arrow shows the direction of the overall turn (here, to the left). The grey arrow shows the direction in which the step changes travel and heading: toward the turn for a step into the turn, and opposite to the turn for a step out of the turn. Dots mark the tripod in stance, which is the same in both; the schematics also define same-side and opposite-side tripods. **C**. Change in travel direction per step for the same-side and opposite-side tripods. A majority of turns are into the turns (blue), but a large fraction of turns are also out-of-turn (373/1317 for same side and 392/1415 for opposite). The black markers are medians (same side: 0.171 vs −0.062; opposite side: 0.148 vs −0.062). **D**. As in panel C, but for heading. Heading changes per step are smaller (medians: same side: 0.133 vs −0.030; opposite side: 0.105 vs −0.039); fraction of out-of-turn steps are smaller (197/1317 for same side and 236/1415 for opposite). **E**. Same-side tripod. Left, change in heading against change in travel direction for the second step of the turn (n = 149 steps); positive values are into the turn. Blue, into-turn steps; orange, out-of-turn steps. The black line is the major-axis regression through the origin (slope 0.57, 95% confidence interval [0.51, 0.64]). Right, through-origin regression lines for steps 1 to 6, with the slope of each given in the key; the step 2 line is drawn thicker. The slope rises from 0.43 at step 1 to 1.01 at step 6. **F**. As in E, for the opposite-side tripod (step 2: n = 174 steps, slope 0.64 [0.58, 0.70]). The slope rises from 0.46 at step 1 to 1.01 at step 6.

To analyze how the fly’s orientation changes on every step, we focused on turns during which the fly maintained a tripod gait. In a tripod gait, there are two legs on one side, and one leg on the other. It is possible that the differences in the change in travel direction reflect this difference, i.e., flies turn away from the side that has two legs (schematic in **Fig. 4B**). To investigate this idea, we calculated the change in travel direction on every step and divided it according to the tripod that was on the ground (**Fig. 4C**). The change in travel direction on each tripod is large with the change being >50 degrees for some steps. Surprisingly, we found that irrespective of which tripod is on the ground, the fly turns in the opposite direction for a sizeable fraction of the steps for both “into the turn” tripod and “out of turn” tripod. Overall, ∼30% of the steps are in a direction opposite to the direction of the turn. However, the turns in the opposite direction are smaller than the turns in the direction of the overall turn (**Fig. 4C**). The same general trend is observed in changes in heading: heading changes also occur both in the direction of the turn and opposite to it (**Fig. 4D**). The fraction of turns in the opposite direction (∼15%) are smaller. Moreover, the change in heading per step is smaller than the change in travel direction.

Despite these differences, step-by-step changes in heading and travel direction are strongly correlated. For both the same-side and opposite-side tripods, larger changes in travel direction are associated with larger changes in heading, irrespective of whether the step is into or out of the turn (**Fig. 4E,F**). The change in heading is initially smaller than the change in travel direction, as indicated by the slope of the relationship between ΔHeading and ΔTravel (**Fig. 4E,F, left**). However, this relationship changes systematically as the turn progresses. To examine this effect, we computed the regression between ΔHeading and ΔTravel separately for each step following turn initiation (**Fig. 4E,F, right**). The slope increases steadily from approximately 0.4–0.5 at the first step to approximately 1.0 by the sixth step, indicating that early in the turn individual steps produce larger changes in travel direction than in heading, whereas later in the turn the magnitudes become comparable. This evolution is observed for both same-side and opposite-side tripods, suggesting that it reflects a general feature of turn execution rather than a specific property of one tripod configuration (i.e., “into the turn” vs. “out of turn” tripod.

The data in Fig. 4E,F shows that ΔHeading and ΔTravel on a step are strongly correlated implying that the same lateral force causes both changes. Moreover, the effectiveness of this lateral force in changing heading relative to travel improves as the turn progresses. To understand this effect further, we considered a simple mechanical model (**Fig. 5A**). At the beginning of a turn, the direction of travel and body heading are aligned. Let *F*_*f*_ and *F*_*l*_ denote the forward and lateral components of the force in the body reference frame. A lateral force contributes to both changes in travel direction and heading. Early in the turn, changes in travel is larger because making changes to travel direction is easier in a slow-moving animal like fly (see discussion) producing an offset *ϕ*between the direction of travel and body orientation. Under these conditions, the forward propulsive force develops a component that opposes further changes in travel direction, while continuing to contribute to forward motion. Consequently, the effectiveness of a given force in changing travel direction decreases as *ϕ* increases. Moreover, the component of *F*_*l*_that produces the turn also decreases. This model predicts that ΔHeading/ΔTravel increases as the turn progresses because for the same *F*_*l*_ ΔTravel is smaller.

**Figure 5.**
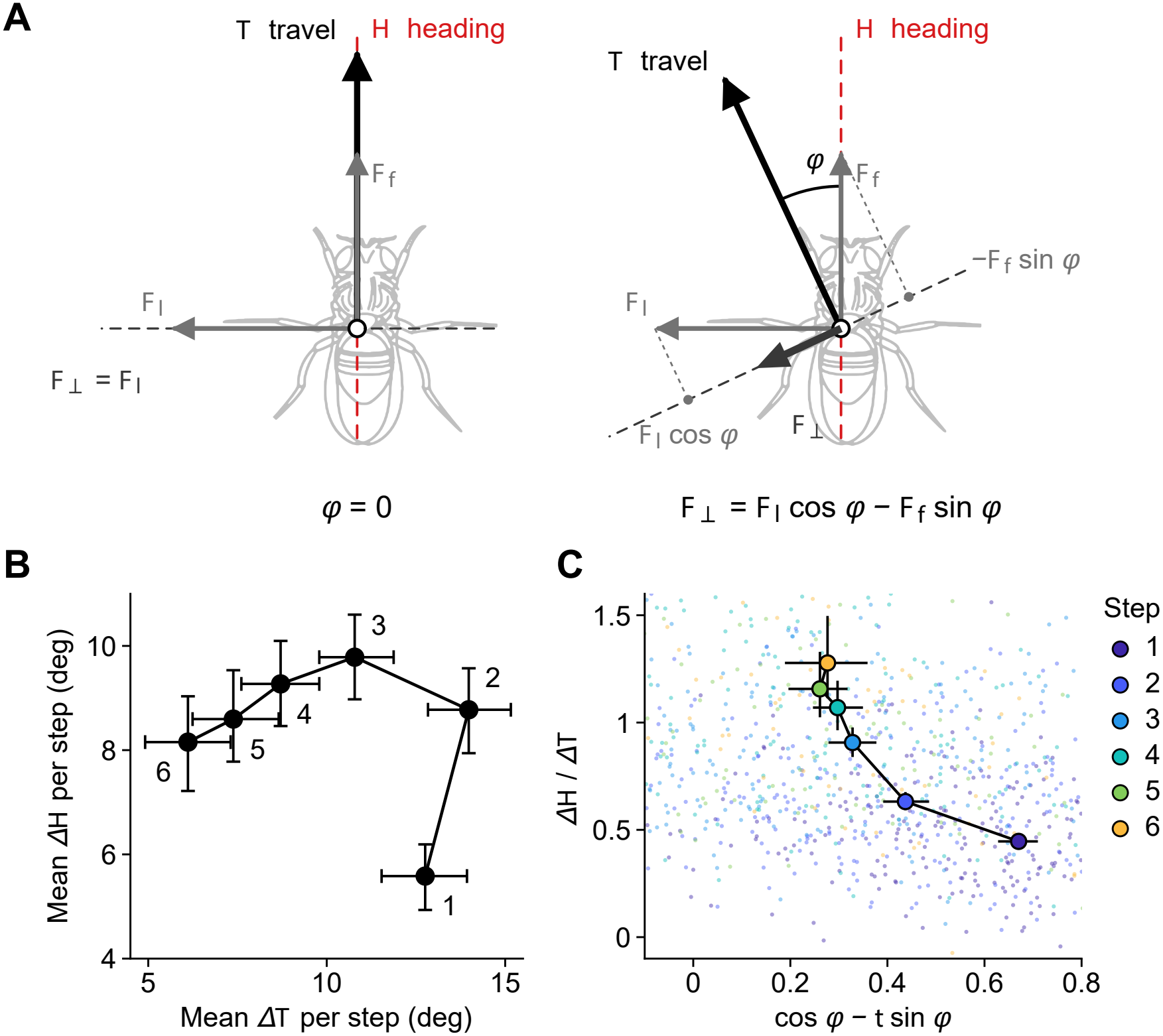
A simple force model explains why travel turns before heading. **A**. Force model of a turn. The legs in stance produce a lateral force, Fl, perpendicular to the body axis, and a fore–aft force, Ff, along it; the body axis defines the heading, H (red, dashed). Only the component of the net force perpendicular to the direction of travel, T(black), rotates the travel direction; this component is F. Left, at turn onset travel and heading are aligned (φ = 0), so all of Fl turns the travel direction (F = Fl) and Ff only drives forward motion. Right, early in the turn travel rotates faster than heading and the angle φ between them grows. The steering contribution of Fl falls to Fl cos φ, and Ff now contributes −Ff sin φ, which opposes the turn, so F = Fl cos φ − Ff sin φ. The resulting change in travel direction is ΔT = F Δt/mv, where Δt is the duration of the step, m the body mass and v the speed. **B**. Mean change in heading (ΔH) against mean change in travel (ΔT) for each of the first six steps after turn onset. Error bars are ±s.e.m. In the first two steps travel changes much more than heading (step 1: 12.8° vs 5.6°). **C**. Ratio of the change in heading to the change in travel in each step (ΔH/ΔT) against the steering term predicted by the model, cos φ − t sin φ, where t = Ff/Fl = 1/ΔTmax for each turn from its largest change in travel in a step. Small points are individual tripod steps, colored by step number after turn onset. large circles show, for each step number, the mean steering term against the mean ΔH divided by the mean ΔT, with 95% confidence intervals from resampling turns (1,000 resamples), joined in step order. As the turn progresses the steering term falls and ΔH/ΔT rises (step 1: 0.67 and 0.45; step 6: 0.28 and 1.28). The axes are zoomed in on the step means.

To test this hypothesis, we examined the average changes in travel direction and heading generated by successive tripod steps (**Fig. 5B**). The first step after turn initiation produces a substantially larger change in travel direction than in heading. In subsequent steps, however, the change in travel direction progressively decreases, whereas the change in heading remains relatively constant. As a result, the ratio ΔHeading/ΔTravel increases steadily throughout the maneuver. Thus, early steps primarily redirect the trajectory of the fly, whereas later steps contribute proportionally more to reorienting the body.

A model where a constant *F*_*l*_ mediates the turn predicts that the ratio Δ*T*/Δ*H* should depend on the quantity (cos *ϕ* − (*F*_*f*_/*F*_*l*_) sin *ϕ*), where *ϕ* is the difference between travel direction and heading. We tested this prediction by comparing measured values of Δ*T*/Δ*H* with the model prediction for individual steps (**Fig. 5C**). The observed relationship is consistent with the model, indicating that a substantial portion of the evolution of the turn can be explained by the changing geometric relationship between the velocity vector and the body axis. Thus, even in the absence of changes in force magnitude or force-generation strategy, the mechanics of the maneuver predicts that travel direction should change more rapidly than heading early in the turn and that heading should subsequently catch up as the turn progresses.

### Changes in leg kinematics are the result of turns rather than the cause of turns

Previous work in flies[3, 4] have suggested that there is a change in footfall patterns associated with turning. However, it is unclear which changes in leg kinematics precede the turn, and how these changes result in change in travel and heading directions. To evaluate changes in leg kinematics, we measured the distribution of leg touchdown coordinates relative to the body as the fly turned, starting five steps before the step that initiates the turn and ending five steps after. First, we measured these coordinates in the fixed global reference frame without correcting for the turn (**Fig. 6A for the schematic**). The global reference frame is defined by fixing the directions of the two axes at the time the fly initiates the turn. Since lateral coordinate changes are related to turning, we present changes in the lateral footfall coordinates of the three tripod legs. We assessed how the touchdown coordinates of the three tripod legs changed relative to the turn. The global coordinate for each of the legs become smaller (i.e., closer to the body) when it is the leg inside the turn and larger when it is outside the turn (**Fig. 6B-D, right**). Surprisingly, we found that there was no change in the position of the touchdown coordinate in the step before the turn. The change is more asymmetrical because the global coordinates of the outside middle and back legs change more than those of the corresponding inside legs.

**Figure 6.**
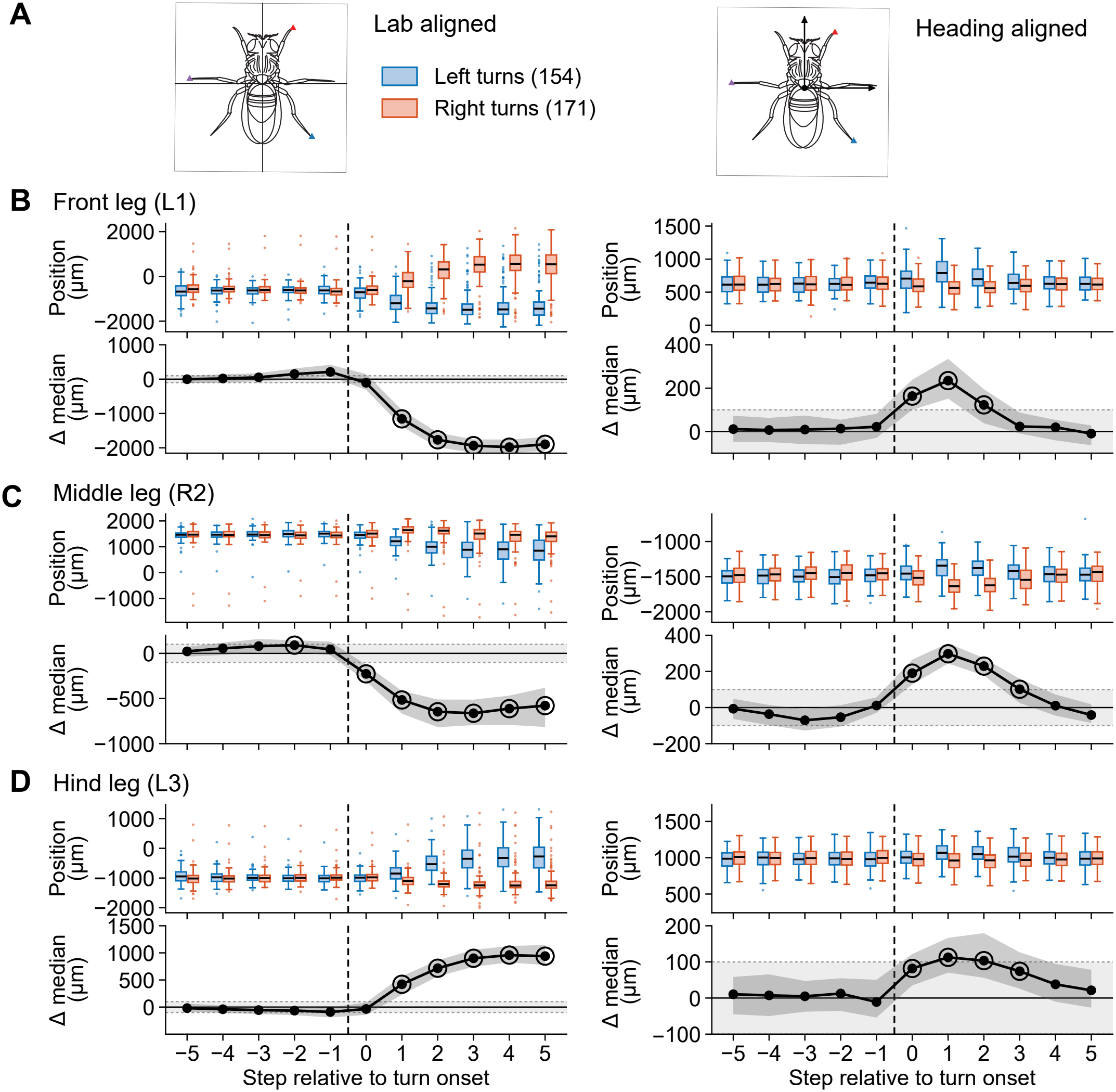
Turns are initiated before changes in leg positioning. **A**. Coordinate frames used in each column. Triangles mark the mean touchdown position of the three legs of one tripod. Left: positions are measured along fixed global axes centred on the body centre of mass. Right: positions are measured along body-fixed axes. **(B–D)** Front (B), middle (C) and hind (D) legs. For each leg, the upper row shows the touchdown coordinates and lower row shows the difference. Steps are lined up so that step 0 is the first step of the turn; the dashed line marks turn onset. Turn onset does not align precisely with stance onset but events after dashed line occur after turn onset. Touchdown coordinates: each box shows the spread of landing positions for one step; blue boxes are left turns (n = 154), orange boxes are right turns (n = 171). Analysis: difference between left-turn and right-turn median touchdown positions (Δ median). Shaded ribbons are 95% confidence intervals from a cluster bootstrap. The grey band marks ±100 μm, which is a tenth of the median step length. Rings mark steps where the difference is significantly different from zero (p < 0.05). A value near zero means left-turn and right-turn footfalls land in the same place, so the fly does not re-orient itself for a turn.

We also examined how these coordinates change in the body-centered coordinate frame (**Fig. 6B-D, left**). In this analysis the body is rotated back on every frame to measure the position of the legs in body-centered coordinates to measure the touchdown position of the legs in body-centered coordinates. This analysis is closer to how much of the analysis for fly turning has been performed. Note that this analysis does not fully correct for the change in travel direction. In this coordinate system, touchdown positions for left and right turns were nearly identical before turn initiation. For all three legs, the median difference between left- and right-turn footfalls remained close to zero during the five preceding steps and stayed within a small region corresponding to less than one-tenth of a step length. Thus, the fly does not appear to reconfigure its touchdown locations before initiating a turn. Differences in touchdown position emerged only after turn onset. The front and middle legs exhibited the largest changes, whereas the hind leg showed a smaller displacement (**Fig. 6D, right**). These changes peaked approximately one step after turn initiation and returned toward baseline within several steps.

Notably, the timing of these shifts coincides with the period over which the fly is turning. Since touchdown positions are unchanged prior to turn onset and diverge only after the turn has begun, the observed changes in leg placement are more consistent with a consequence of the turn than with a mechanism that initiates it.

These data suggest that leg touchdown coordinates do not change before turn initiation. The changes in turn in the global reference frame suggests that the change in the position of the leg coordinates is the effect of the turn rather than the cause of the turn. To further demonstrate that the change in touchdown coordinates is the effect of the turn, we plotted the leg coordinates as a function of time for the median turn. Once again, there is little change in the position of the touchdown coordinate at the moment the turn is initiated (**Fig. 7A, compare open triangle to the darkest solid point**). The change in coordinate is consistent with the direction of the turn. That the footfall pattern does not change in body-centered coordinates is clear from the plot of the footfall pattern in the body-centered coordinates. We also plotted the stance trajectory, and, similar to the touchdown position, it changes after the initiation of the turn (**Fig. 7B**). The first step during turn initiation (dotted line) is indistinguishable from straight walking; subsequent steps are different in orientation and length as the turn is executed.

**Figure 7.**
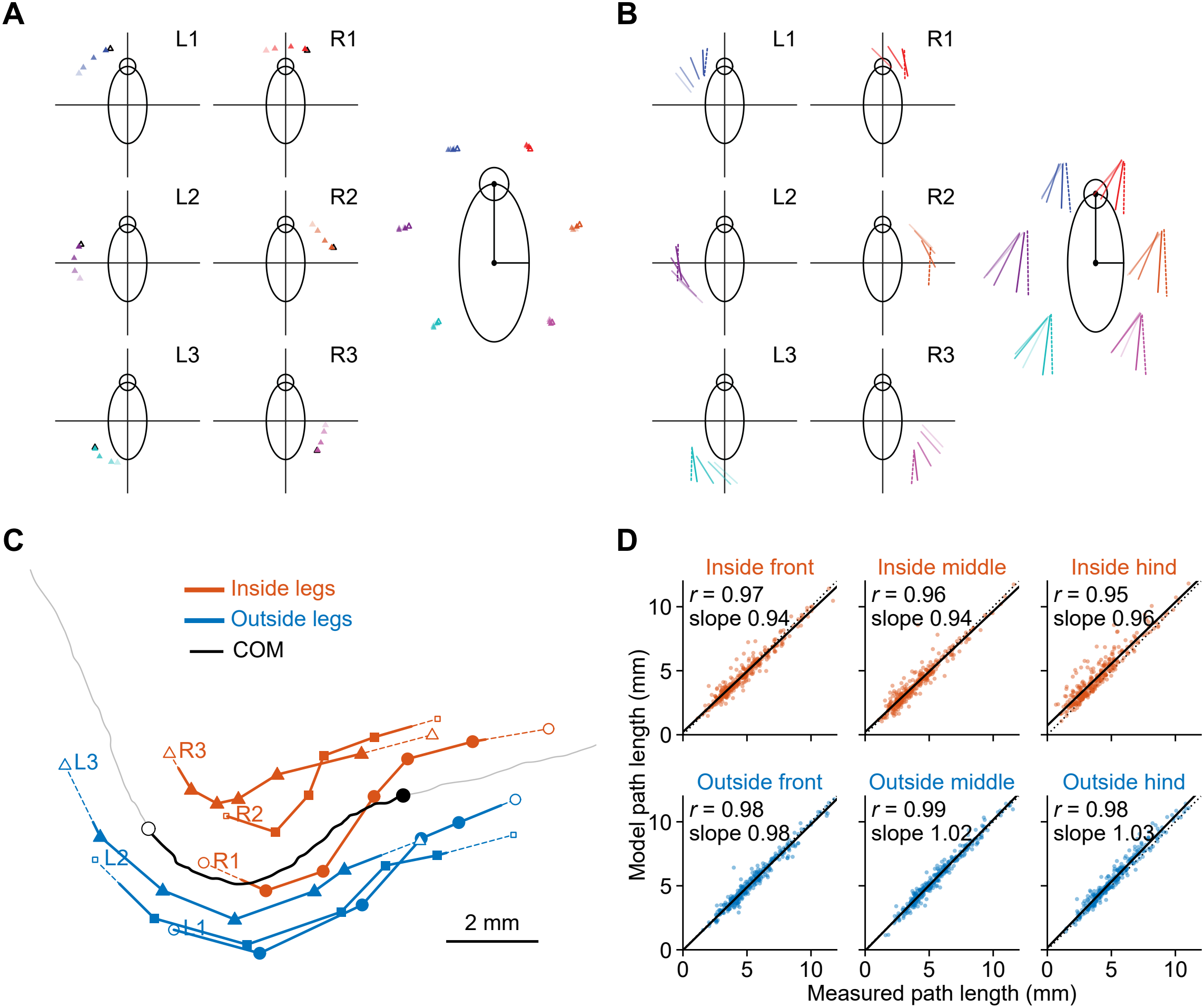
Changes in touchdown position and step length follow changes in turning for the median turn. **A**. The footfall pattern for the median left turn shows that the footfall pattern changes after the turn has initiated. The touchdown coordinate for the first step is in the darkest shade compared to step just before the turn in open triangle. Right panel shows the touchdown coordinates of all six legs in the body-centered reference frame. **B**. Leg excursion during a stance is shown. The dotted line - showing the stance excursion during the first step does not change from the prior period. Right panel shows the excursions of all six legs in the body-centered reference frame. **C**. An example right turn in arena coordinates. Lines join the successive footprints of each leg (circles, front; squares, middle; triangles, hind) for the inside legs (orange, R1 to R3) and the outside legs (blue, L1 to L3). Filled markers and solid lines mark the footprints within the turn, open markers and dashed lines mark footprint before or after the turn. The black line is the path of the center of mass (COM) during the turn, and the grey line is the COM path before and after the turn. In this turn the inside legs covered 4.56–6.68 mm (R1 6.68, R2 5.09, R3 4.56 mm), the outside legs 7.32–8.19 mm (L1 8.19, L2 8.06, L3 7.32 mm) and the COM 6.59 mm. **D**. Model path length, the path length of each leg during the turn predicted by a geometry model, plotted against the measured path length. In the geometry model each foot is fixed at its median pre-turn position on the body, and the body is steered so that it points along the direction of travel of the COM; predicted footprints are taken at the leg’s mid-stance frames and measured in the same way as the real footprints.

The observation that outside legs travel farther than inside legs is often interpreted as evidence that turning is generated through asymmetric leg movements. However, this asymmetry can also arise as a simple geometric consequence of a body moving along a curved trajectory. To distinguish between these possibilities, we asked whether the distances traveled by individual legs could be predicted solely from the geometry of the turn. For each turn, we calculated the path length expected for each leg assuming that the fly behaves as a rigid body that points along its direction of travel, with each foot fixed at its pre-turn position relative to the center of mass (Methods). We then compared these predicted path lengths with the measured path lengths of individual legs (**Fig. 7C**). The agreement between prediction and measurement is striking. For all six legs, measured path lengths are highly correlated with the values predicted from geometry alone (*r* = 0.95 − 0.99; **Fig. 7**).

Moreover, the regression slopes are close to unity for both inside and outside legs (0.94-1.03), indicating that the model accurately predicts not only relative differences among turns but also the absolute magnitude of the leg path lengths.

These findings suggest that much of the asymmetry between inside and outside legs emerges naturally from the geometry of a body moving along a curved path. Thus, the observation that outside legs travel farther than inside legs is not, by itself, evidence that turning is produced by asymmetric leg kinematics. Instead, the measured leg trajectories closely match the distances expected from rigid-body motion, indicating that the asymmetry is largely a consequence of the turn itself.

### A simple model suggests that small observed changes in leg kinematics are insufficient to mediate turns

The analyses above suggest that touchdown positions and stance trajectories change only after turn initiation. However, it remains possible that the relatively small changes in leg position that occur during the turn are nevertheless sufficient to generate the forces required for turning. To evaluate this possibility, we constructed a simple geometric model that estimates the lateral component of the force generated by each leg from its position relative to the fly’s center of mass (**Fig. 8A**). We assumed that each stance leg acts as a rigid strut and transmits force along the line connecting the tarsal contact point to the center of mass. Under this assumption, the lateral component of each leg’s force direction can be calculated from the three-dimensional geometry of the leg, assuming that the center of mass is 500 μm above the ground (Methods). The model predicts that the middle leg contributes substantially more lateral force than either the front or hind leg because it is positioned almost directly lateral to the body, whereas the front and hind legs are oriented more diagonally.

**Figure 8.**
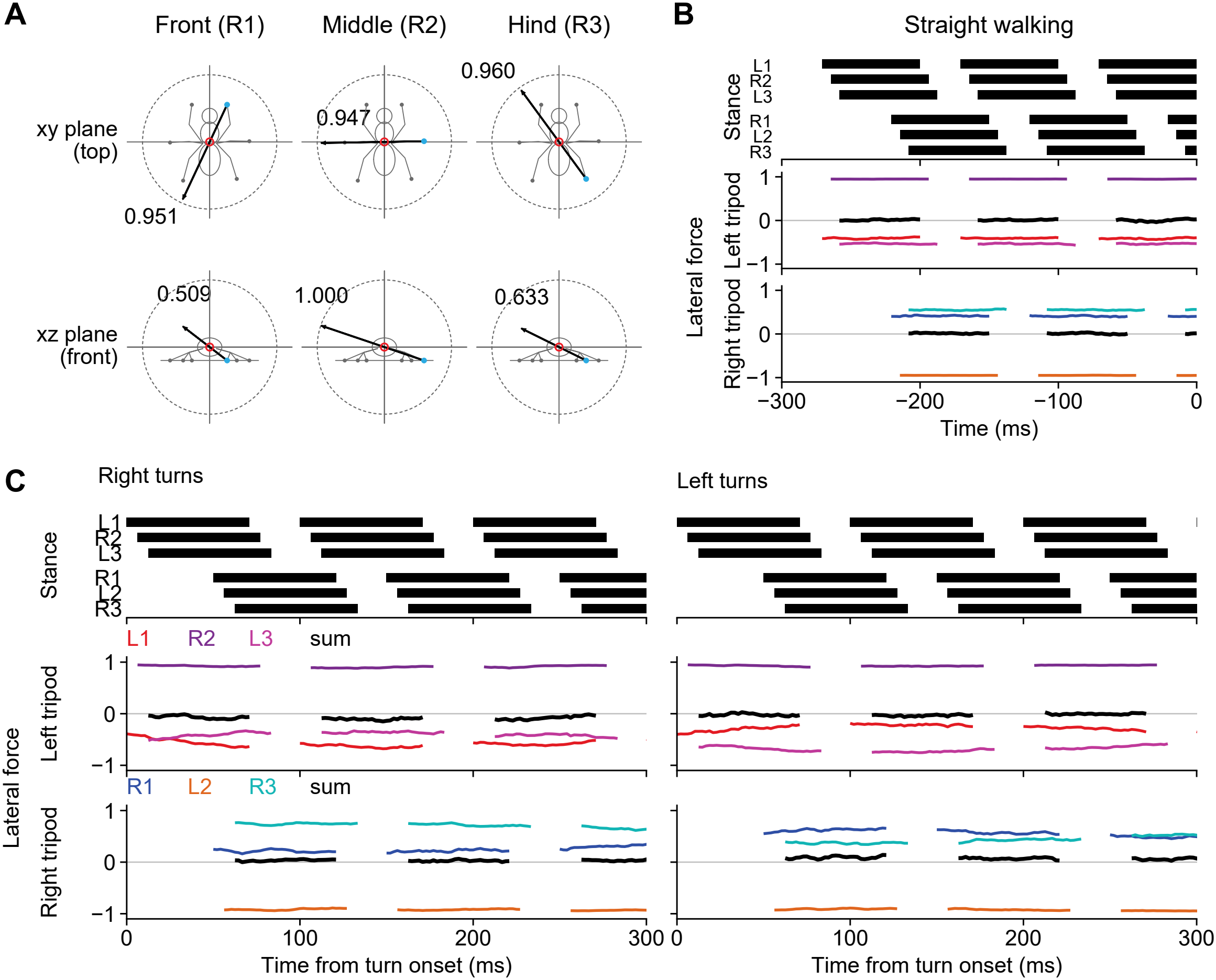
Changes in leg position is unlikely to cause turning. **A**. Deriving the lateral force component from two orthogonal projections. Each leg in stance is modelled as a rigid strut: the force it transmits acts along the line from the tarsal tip to the body center of mass. Foot position is combined with a body height of 500 μm to give a three-dimensional vector. From left to right, the right front (R1), middle (R2) and hind (R3) legs; left legs are mirror images. In each diagram the grey fly is drawn to scale with all six contact points, cyan marks the foot under consideration, and the red circle is the center of mass. The arrow runs from that foot through the centre of mass; the dashed circle marks unit length, so the distance from the centre to the arrowhead gives the magnitude of the projection. For each leg, the top diagram is the projection onto the horizontal (xy) plane and the bottom diagram is the projection onto the frontal (xz) plane. Because x^2^ + y^2^ + z^2^ = 1, the two projection magnitudes combine as x = √(|Pxy|^2^ + |Pxz|^2^ − 1), yielding lateral components of 0.403, 0.947 and 0.567 for the front, middle and hind legs. The middle leg is planted lateral to the body, so almost its entire vector is lateral; the diagonally placed front and hind legs retain far less. **B**. Straight walking. Top, stance (bars) and swing (gaps) for the six legs, grouped by tripod: L1, R2, L3 above and R1, L2, R3 below. Middle, lateral force component of the left tripod, showing L1 (red), L3 (magenta) and R2 (purple) individually together with their sum (black). Bottom, the same for the right tripod: R1 (blue), R3 (cyan) and L2 (orange). Each leg’s trace is drawn while that leg is in stance; the sum is drawn only while all three legs of a tripod are in stance. **C**. Sharp turns. Plotted as in (B), for right turns (middle column) and left turns (right column), aligned to turn onset at 0 ms and spanning approximately three steps.

We first applied this model to straight walking (**Fig. 8B**). Although individual legs generate substantial lateral forces, the contributions from the three legs within a tripod largely cancel one another. As a result, the summed lateral force for each tripod remains close to zero. The model therefore correctly predicts that the geometry of normal tripod walking produces little net turning force despite substantial lateral forces generated by individual legs.

We next applied the same analysis to sharp turns (**Fig. 8C**). If the changes in touchdown position observed during turning were responsible for generating the maneuver, the model should predict a substantial change in the summed lateral force during the turn. Instead, only modest changes in the net force were observed despite the clear alterations in leg position associated with turning. The summed lateral forces remained relatively small and were not sufficient to account for the magnitude of the observed trajectory changes.

These results suggest that the measured changes in leg placement are unlikely to be the primary cause of turning. Together with the observation that touchdown positions and stance trajectories change only after turn initiation (**Figs. 6–7**), the model indicates that the kinematic changes associated with turning are largely consequences of the maneuver rather than the mechanism that initiates it. The geometry of the legs is sufficient to explain straight walking but does not produce the large turning forces required to generate sharp turns. Thus, turning is more likely to arise from changes in force production by the legs than from the relatively small changes in leg kinematics observed during the maneuver.

## Discussion

A major challenge in understanding insect turning has been the lack of methods that can simultaneously resolve body motion and leg kinematics over long periods of natural locomotion. Most previous approaches have required either tethering, small arenas, or trade-offs between field of view and spatial resolution. RAFTS overcomes these limitations by continuously tracking freely walking flies in a large arena while maintaining high spatial magnification and a sampling rate of 480 Hz. The system therefore provides uninterrupted recordings of both body trajectory and individual leg movements during naturally occurring turns. This combination is important because the key quantities involved in turning - changes in travel direction, changes in body heading, and the timing of individual steps - all occur on the timescale of tens of milliseconds. The ability to continuously track freely moving flies at this resolution revealed features of turning that would be difficult to infer from body trajectories alone, including substantial step-to-step variability, transient movements opposite the eventual turn direction, and distinct travel and heading dynamics.

Consistent with previous work in flies[3, 21], and other insects[1], we find that the flies maintain a tripod gait during most turns. The preservation of tripod walking implies that turning does not arise from a wholesale reorganization of the locomotor pattern.

The initiation of a sharp turn occurs without changes in leg kinematics. This result might seem to contradict other studies in insects that emphasize the role of leg kinematics[5-18]. In Drosophila, Deangelis et al.[3] reported a variety of kinematic parameters that are correlated with changes in heading; they found changes in swing and stance durations and directional changes in leg movement. However, since this study only examines heading changes in a limited range of speed, it is possible that this dataset does not include sharp turns. Alternatively, it is possible that these data report steps following the initiation of a turn. Similar limitations exist for other recent studies[4]. In the classical work by Strauss and Heisenberg[21], although the orientation of the body and footfall patterns are analyzed, they are not analyzed in relation to the dynamics of the turn.

The work closest to ours is that of Jindrich and Full[1] who combined measurements of leg kinematics and ground reaction forces during cockroach turning. They found that cockroaches maintain a tripod gait during turns and that turning results primarily from changes in force production rather than large changes in leg kinematics. In particular, foot placement changed very little during turning, and the observed kinematic asymmetries were insufficient to predict either the magnitude or direction of the forces responsible for the maneuver. The authors concluded that leg kinematics alone could not infer turning dynamics and suggested that some apparent kinematic differences may reflect changes in body motion relative to the legs rather than active mechanisms for generating the turn. Our results extend this conclusion by examining the temporal structure of sharp turns. By aligning turns to the initiation of the maneuver, we show that the major changes in touchdown position and stance geometry emerge only after travel direction has already begun to change. Consistent with this interpretation, we show no change in leg kinematics relative to the body. In other words, observed changes in leg kinematics result from changes in body movement. Together, these findings suggest that, at least for sharp turns, changes in force production precede measurable changes in leg kinematics and that many of the kinematic asymmetries observed during turning are consequences rather than causes of the turn.

These findings suggest that the mechanisms underlying turning may differ from those traditionally proposed, at least for spontaneous sharp turns in flies. Rather than requiring changes in leg kinematics to redirect forces, our results suggest that these turns can be initiated through changes in force production without detectable changes in leg movements. This mechanism may represent one of several strategies by which legged animals generate turns. Our data suggest the following model for sharp turns: First, there is a strong correlation between changes in travel direction and heading direction on a step-by-step basis, implying that each step produces a net turning force (F⊥) responsible for changes in both travel direction and heading. Second, this turning force has a larger effect on travel than on heading. The larger effect on travel is because flies walk at low speeds relative to their length. The effect of this force on changing the direction of travel depends on the total impulse divided by the forward momentum. Essentially, the faster the fly is traveling, the smaller the change in travel direction.

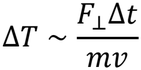

where *m* is mass and *v* is forward speed. The change in heading direction depends on the moment arm and the moment of inertia.

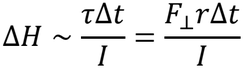

where *r*is the moment arm and *I*is the moment of inertia. These considerations give the following relationship:

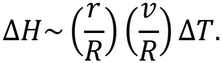

Because 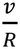 is quite small, the changes in travel direction initially lead heading. Third, as the fly executes its turn and the fly’s travel and heading directions become different, the forces that drive heading and travel direction changes are now different; a smaller component of F_⊥_now drives travel. Moreover, the forces that propel the fly forward also oppose changes in the travel direction, allowing the heading to catch up to travel. This model is also consistent with the observation that the fraction of out-of-turn steps increases late in the turn and that the fraction of turns where travel is out-of-turn is higher than that where heading is out-of-turn. Overall, our work supports a model of turning in which the animal produces lateral forces to initiate the turn; these forces develop quickly and reach their peak during the second step.

If turning is generated by a persistent lateral force, an important question is how the opposing tripod sustains the turn during the subsequent step. Here, we propose an additional function for transverse leg separation during walking. Transverse leg separation has previously been suggested to reduce interference between adjacent legs during locomotion and prevent leg entanglement during long strides[21, 22], as well as to increase stability by widening the support polygon[23, 24]. We suggest that this geometry provides a further mechanical advantage. By positioning the middle leg farther from the body, the lateral force generated by the two legs on one side of the body can be balanced by the lateral force generated by the single middle leg on the opposite side during straight walking. In this framework, turning arises from a transient imbalance in these forces. A fly could therefore generate a turn by increasing force production on one side of the body while maintaining the same basic gait pattern. For example, during a step in which the left middle leg is part of the stance tripod, a right turn could be initiated by increasing force production by that leg. During the following stance phase, the fly could sustain the same turn by increasing force production in the left front and hind legs, which together would provide a comparable lateral force. Thus, the transverse arrangement of the legs may simultaneously facilitate stability, prevent leg interference, and allow continuous force generation during turning without requiring major changes in gait or leg kinematics.

The results here have important implications for the neural control of turning. Recent studies have identified descending neurons that influence body rotation and steering-related leg movements[4, 25]. DNa02 shortens strides on the inside of a turn and is preferentially associated with rapid, decelerating turns, whereas DNg13 lengthens strides on the outside and is preferentially associated with accelerating turns. Activity in both neurons precedes measured body rotational velocity, supporting a causal role in steering execution.1 However, these studies define turning primarily through body yaw on a spherical treadmill and do not independently resolve travel direction. Consequently, neural activity that precedes body rotation need not precede the initial redirection of the trajectory. In light of our results, at least part of the activity attributed to “turn generation” could instead contribute to reorienting the body after travel direction has already changed. The turns produced by these descending neurons are much smaller than those observed during sharp turns, but are of the same order of magnitude as the difference between travel and heading (or T-H ≡ *ϕ*).

This possibility is consistent with the broader organization of descending steering pathways. DNa02 participates in compensatory turns driven by errors between an internal goal and the head-direction system, while both DNa02 and DNg13 receive movement-related and visual-region inputs[4, 25]. These findings raise the possibility that descending steering circuits participate in feedback control that reduces the mismatch between travel direction and body heading. The central complex contains the requisite representations of both the heading and travel directions[26].

## Limitations

In keeping with previous work[3, 27], the sharp turns analyzed here are spontaneous turns limited to speeds >15 mm/s. Turns executed at lower speeds, elicited by sensory stimuli, or involving more gradual changes in direction may rely on different biomechanical mechanisms. Indeed, simple mechanical models demonstrate that turns can be generated through multiple mechanisms. For example, Proctor and Holmes[28] showed that transient changes in the center of pressure, leg stiffness, or foot placement can generate substantial turns over a few strides. These findings suggest that no single biomechanical mechanism underlies turning. Although our results indicate that sharp turns can be initiated without detectable changes in leg kinematics, other turning behaviors may involve changes in leg placement, force production, or the mechanical properties of the legs.

## Methods

### Data Collection

#### Subjects

We recorded from N=39 wild-type Berlin-K *Drosophila melanogaster*. Recordings each lasted roughly 1 hour. Some flies were recorded more than once, giving 44 recordings in total.

#### Arena

We constructed an enclosed gantry arena in which flies walked freely between two circular Plexiglas plates (30 cm diameter). The plates were separated by an annular spacer (35 cm outer diameter, 30 cm inner diameter), which formed a 30 cm-diameter chamber in which the fly could walk. The arena was temperature controlled to 25°C. Below the arena sat a 480 Hz greyscale Basler acA800-510uc camera affixed to a pair of orthogonal linear actuators controlled independently. We could then control the position of the camera in 2-dimensional space by adjusting the position of each actuator. We recorded with a resolution of 600 × 592 pixels, with a scale of 9.6 microns per pixel, for a recorded space of 5.76mm × 5.68mm, large enough for each fly to be completely in the frame. While the fly was being recorded, computer vision software YOLO was performed in real-time to estimate the center of mass (COM) of the fly in the frame. This automatically engaged the camera motors to allow us to keep the COM of the fly near the center of the frame. The arena additionally has a fixed overhead camera to assist the operator, and two overhead lights, one white, to control visual cues, and one red, for use in optogenetic stimulation experiments which were not used in this paper.

#### Post-collection Preparation

After recording was completed, video was reprocessed with a finer-tuned YOLO[29] to track the COM of the body and the COM of the head. Each COM was estimated to be the center of the bounding box of the object of interest provided by YOLO. The position of each foot was tracked with DeepLabCut (DLC)[30].

#### Preprocessing

Head and body COMs were smoothed using MATLAB’s built-in smooth data function with the rloess method which performs a robust quadratic smoothing with a window of 480 frames (1 s). The heading, *H*, was determined by the angle of the vector from the body COM to the head COM. The travel direction, *T*, was computed from the frame-to-frame displacement of the smoothed body COM as

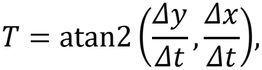

where *Δx* and *Δy* are the changes in the *x*- and *y*-coordinates between consecutive frames, *Δt* is the frame interval (1/480 s), and atan2 returns the angle in the correct quadrant. The yaw rate and the rate of change of travel direction were then computed as *ΔH*/*Δt* and *ΔT*/*Δt*, respectively.

#### Sharp turn detection

Sharp turns were defined as turns in which the travel direction changed by π/5 radians within 300 ms. Turns within 0.1 s (48 frames) of the start or end of a walking bout were ignored, and successive turns had to be at least 0.3 s (144 frames) apart. To isolate sharp turn behavior, we further imposed that for 1s both before and after the turn, the heading and travel directions remained within π/12 radians, so that the fly is walking roughly forward. Finally, we then manually removed 32 turns that exhibited atypical oscillating behavior in the movement trajectories, leaving 325 ‘clean’ turns. We then, using a GUI, manually marked the start and end of each turn based on the alignment of the heading with the direction of travel.

#### Stance detection

To determine when each leg was in stance, we found the global coordinates of the foot by adding the relative position of the foot to the body COM. This was smoothed with a moving average of 5 frames (∼10 ms). The speed in global coordinates was computed and the foot was considered still and likely in stance when its speed was less than 48 microns per frame (∼2mm/s). Stances less than 10 and greater than 200 frames were considered erroneous due to noise or tracking error and removed.

#### General note on statistics

Specific details on statistics can be found below. Unless stated otherwise, the sample comprises 325 sharp turns from 44 recordings. Confidence intervals are percentile bootstrap intervals following previous work[31]. Where the data contain several observations per turn or per recording (steps, stances and touchdowns), resampling was done at the level of turns or recordings rather than individual observations, so that the confidence intervals reflect variation between turns and animals. Analyses were carried out in MATLAB (R2026a and R2026b).

#### Global and Heading directions

For comparison in the fly-oriented frame, head and leg positions were rotated around the body COM so that the heading faced up. For comparisons in the global frame, data was rotated around the body COM so that the initial, straight-walking travel direction faced right.

#### Coherence calculations

Coherence, *ψ*, was calculated as in previous work[3, 19]

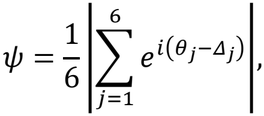

where *θ*_*j*_ is the phase of leg *j*, computed from the Hilbert transform of the position of the foot along the fore–aft axis, and *Δ*_*j*_ is the phase template of tripod walking: 0 if the leg is in the reference tripod, *π* otherwise. Foot positions were mean-subtracted and Hilbert-transformed separately within each stride, defined from one L1 touchdown to the next, and ψ was computed in every frame; frames before the first and after the last complete stride were left undefined. Step coherence was the mean of ψ over one stride. A stride was assigned to the pre-turn period if its midpoint fell within the 277 frames (577 ms) before turn onset, and to the turn if its midpoint fell between turn onset and offset. For each turn, step coherence was averaged within each period, and the two periods were compared across turns with a paired Wilcoxon signed-rank test.

#### Travel, heading and sideslip

Travel (*T*) is the direction in which the COM moves and heading (*H*) is the orientation of the body axis, as defined above. Sideslip was defined as

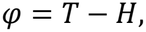

wrapped to [−*π, π*]. Turn direction was taken as the sign of the change in travel between turn onset and offset. To pool left and right turns, angles and angle changes were multiplied by this sign, so that positive values always indicate rotation into the turn, and lateral leg coordinates were mirrored in the same way. Times are given relative to turn onset.

#### Turn-aligned kinematics

Each turn was aligned to its onset frame with a window of 277 frames (577 ms) before onset. Speed was computed from the frame-to-frame displacement of the smoothed COM, and the angular velocities of travel and heading as the time derivatives of the two angles. For the example turn (Figure 2), stance periods were taken from the stance detection described above, footprints were plotted in arena coordinates and the track in the same coordinates, and the grey window marks the turn from onset to offset. For the population heatmaps (Figure 3A–D), each row is one turn. Travel and heading change were expressed as the absolute change in angle from the first frame of the aligned window, and sideslip as the absolute difference between the net travel and net heading changes. Rows in Figure 3A and 3B were sorted in descending order of peak absolute travel change; rows in C were sorted independently by mean post-onset sideslip. The trace below each heatmap is the mean across turns with the shaded standard deviation.

#### Instantaneous turn rate

The instantaneous turn rate was computed as the time derivative of the sign-corrected sideslip,

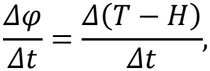

so that positive values indicate that travel is rotating faster than heading. The rate was averaged within a pre-onset baseline window (Pre, −50 to 0 ms) and within successive 50 ms bins after onset, out to 500 ms. For each post-onset bin, the paired difference from Pre was computed for every turn, and the mean difference and its 95% confidence interval were estimated by bootstrap resampling of turns (5,000 resamples).

#### Steps and per-step angle changes

Steps were assigned to a turn if their midpoint fell between turn onset and offset, and they were numbered in time order from onset, so that step 1 is the first tripod stance of the turn, whichever tripod it belongs to. For each step, the changes in travel (Δ*T*) and heading (Δ*H*) were taken between the start and end of the bout and sign-corrected by turn direction. The same-side tripod is the tripod that contributes two legs on the inside of the turn; the opposite-side tripod contributes one. In figure 4 (C and D), steps were classified as into-turn or out-of-turn by the sign of the per-step change, and black markers give medians. In E and F, the relationship between Δ*H* and Δ*T* at each step number (1 to 6) was fitted by major-axis (type II) regression constrained to pass through the origin, which is appropriate because both variables carry measurement error. The 95% confidence interval on each slope was obtained from 5,000 bootstrap resamples of steps.

#### Model for Biomechanics of turning (Figure 5)

In the model, the force component perpendicular to the direction of travel is

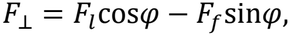

where *F*_*l*_ and *F*_*f*_ are the lateral and forward forces in the body frame, and the change in travel during a step is

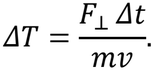

As the sideslip *φ* grows during a turn, the model therefore predicts that the steering term cos*φ* − (*F*_*f*_/*F*_*l*_)sin*φ* decreases and that heading changes more relative to travel, so that *ΔH*/*ΔT* increases. Steps were defined as in Figure 4. For each step, *ΔT* and *ΔH* were taken from the start to the end of the bout and sign-corrected by turn direction, and *φ* was averaged over the bout. The ratio *F*_*f*_/*F*_*l*_ was estimated separately for each turn as *t* = 1/*ΔT*_max_, where *ΔT*_max_ is the largest change in travel among that turn’s steps (*F*_*f*_/*F*_*l*_ = 1/*ΔT* when *φ* = 0). Turns with *ΔT*_max_ < 3° were excluded, because *t* becomes very large. For each of steps 1–6, the steering term cos*φ* − *t*sin*φ* was averaged across turns, and *ΔH*/*ΔT* was computed as the mean *ΔH* divided by the mean *ΔT*. 95% confidence intervals for both were obtained by resampling whole turns with replacement (1,000 resamples). Individual steps are shown as their own *ΔH*/*ΔT*, for steps with |*ΔT*| ≥ 0.02 rad. In B, points show the mean *ΔT* and *ΔH* at each step number, with error bars of ± s.e.m.

#### Touchdown position

A touchdown was defined as the first frame of a stance. Touchdown positions relative to the body COM were expressed in two frames: the global reference frame, with fixed global axes centered on the COM, and the heading frame, with axes fixed to the body. Steps were numbered relative to turn onset: step 0 is the first touchdown at or after onset, and steps −5 to +5 were analyzed. For each leg (L1, R2 and L3) and step, the difference between the median touchdown position for left turns and that for right turns (Δ median) was computed. Its 95% confidence interval was estimated by a hierarchical cluster bootstrap (5,000 replicates) that resampled recordings with replacement and then turns with replacement within each drawn recording, which preserves the pairing of steps within a turn. Two-sided bootstrap *p*-values were corrected across all step × leg comparisons by the Benjamini–Hochberg procedure (false discovery rate < 0.05). Because our central claim concerns the absence of a change before onset, pre-onset steps were also tested. The analysis comprised 10,649 touchdowns from 325 turns.

#### Median step positions around turn onset

Touchdowns of each leg were numbered relative to turn onset as in Figure 6, with step 0 being the first touchdown at or after onset. For each leg and step, the median touchdown position relative to the COM and the median stance vector (liftoff position minus touchdown position) were taken across all turns. In 7A and 7B only left turns are shown. Figure 7A shows the median touchdown positions for steps −1 to +3. Step −1 is an open triangle, step 0 is solid, and the markers for steps +1 to +3 fade with step number. In Figure 7B, each step’s excursion is drawn from its median touchdown position to that position plus its median stance vector.

#### Ground distance covered by each leg

Footprints were defined as the leg-tip position at mid-stance and were converted from body-frame to arena coordinates using a rigid rotation for each turn. For each leg, successive footprints were joined by straight lines and the resulting trail was cut at turn onset and offset. Ground distance was the length of the trail between these two points. A leg was included for a turn only if it had a footprint at or before onset and at or after offset (319–325 turns per leg). COM path length was the length of the smoothed COM trajectory between onsets and offsets. Legs were classified as inside or outside according to turn direction. The example in Figure 7C is turn 81, a right turn, shown from the last footprint of each leg before onset to the first after offset.

Leg path lengths were predicted from the COM trajectory by treating each foot as a point fixed to a body that points along the direction of travel. The position of foot *j* relative to the COM, **r**_*j*_, was the median of its body-frame mid-stance positions before turn onset in that turn, or its median across all turns if it had fewer than two stances before onset. The direction of travel *τ*(*t*) was computed from the velocity of the smoothed COM, holding the last valid value when speed fell below 1 mm/s. The model heading was *τ*(*t*). The measured heading during the turn was not used. The position of foot *j* was

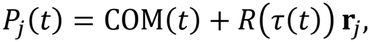

where *R* is a rotation matrix. Predicted footprints were *P*_*j*_ at the measured mid-stance frames of leg *j*, and predicted path lengths were computed from them in the same way as measured path lengths. Agreement between predicted and measured path lengths was quantified for each leg by the Pearson correlation coefficient (*r*) and the slope of an ordinary least-squares fit.

#### Model to assess the role of leg position in generating turning

To estimate each leg’s contribution to turning, each leg in stance was modeled as a rigid strut, so that the force it transmits acts along the line from the tarsal tip to the COM. Because the height of the COM was not measured, it was assumed to be 500 μm above the ground based on previous work[32]. For leg *j*, the foot-to-COM vector

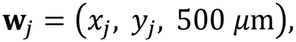

where *x*_*j*_ and *y*_*j*_ are the lateral and fore–aft components in the body frame, was normalized to a unit vector

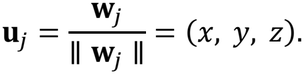

The model therefore gives the direction of each leg’s force; magnitude is the same for each leg. The lateral component *x* was obtained from the magnitudes of the projections onto the horizontal and frontal planes,

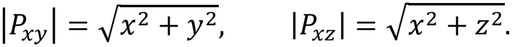

Because *x*^2^ + *y*^2^ + *z*^2^ = 1,

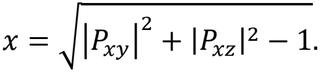

Figure 8A uses the mean touchdown positions of the right legs relative to the COM in the body frame: (−649.1, 1386.2) μm for R1, (−1476.7, 24.8) μm for R2 and (−1009.9, −1379.4) μm for R3. These give lateral components of 0.403, 0.947 and 0.567; the left legs are mirror images. In Figure 8B and C, the lateral component of each leg was computed in every frame in which that leg was in stance, and the tripod sum only while all three legs of the tripod were in stance. Straight walking was taken from the 300ms before turn onset.

---

**Figure 1-S1.**
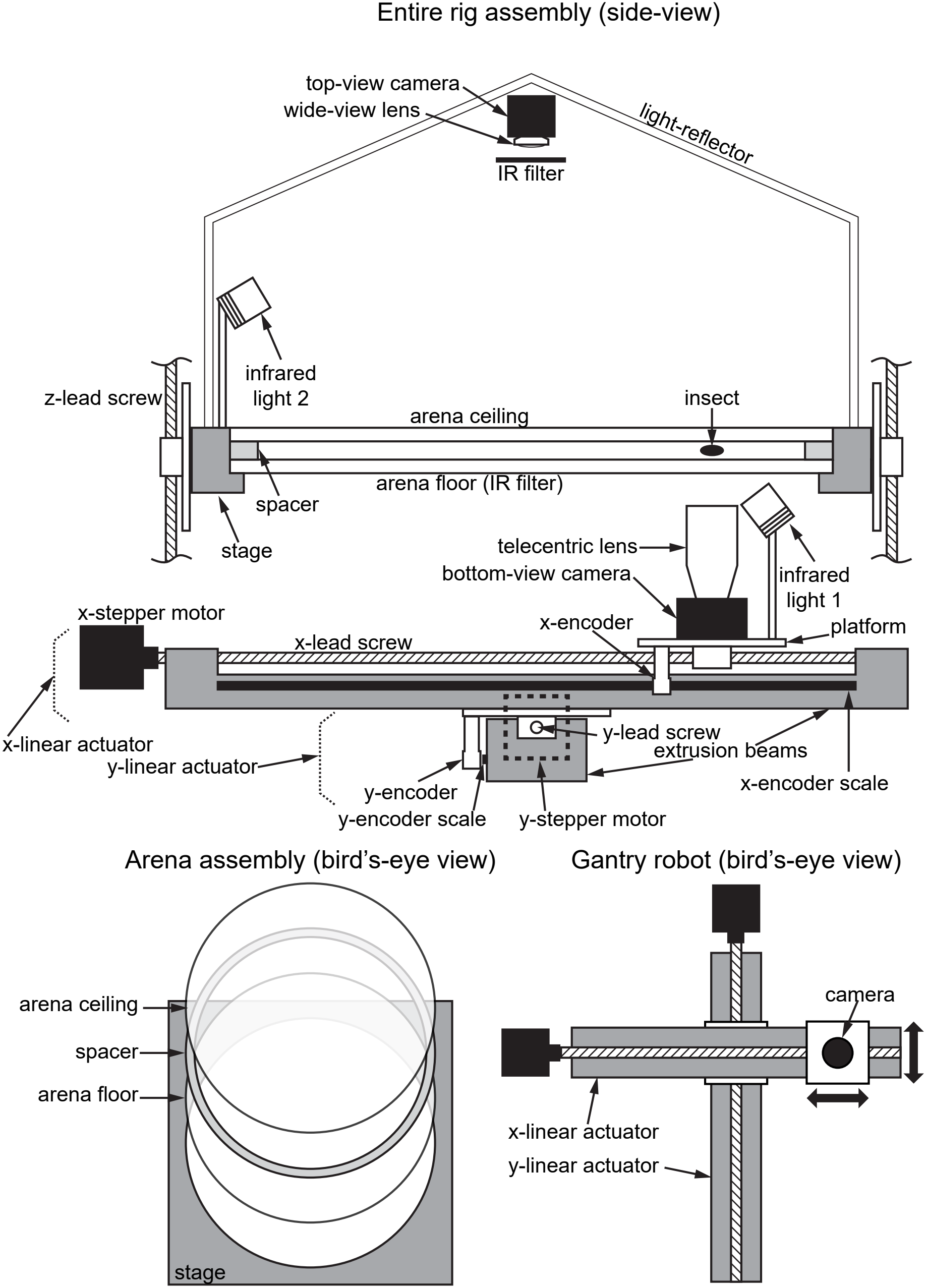
Gantry Hardware.

**Figure 1-S2.**
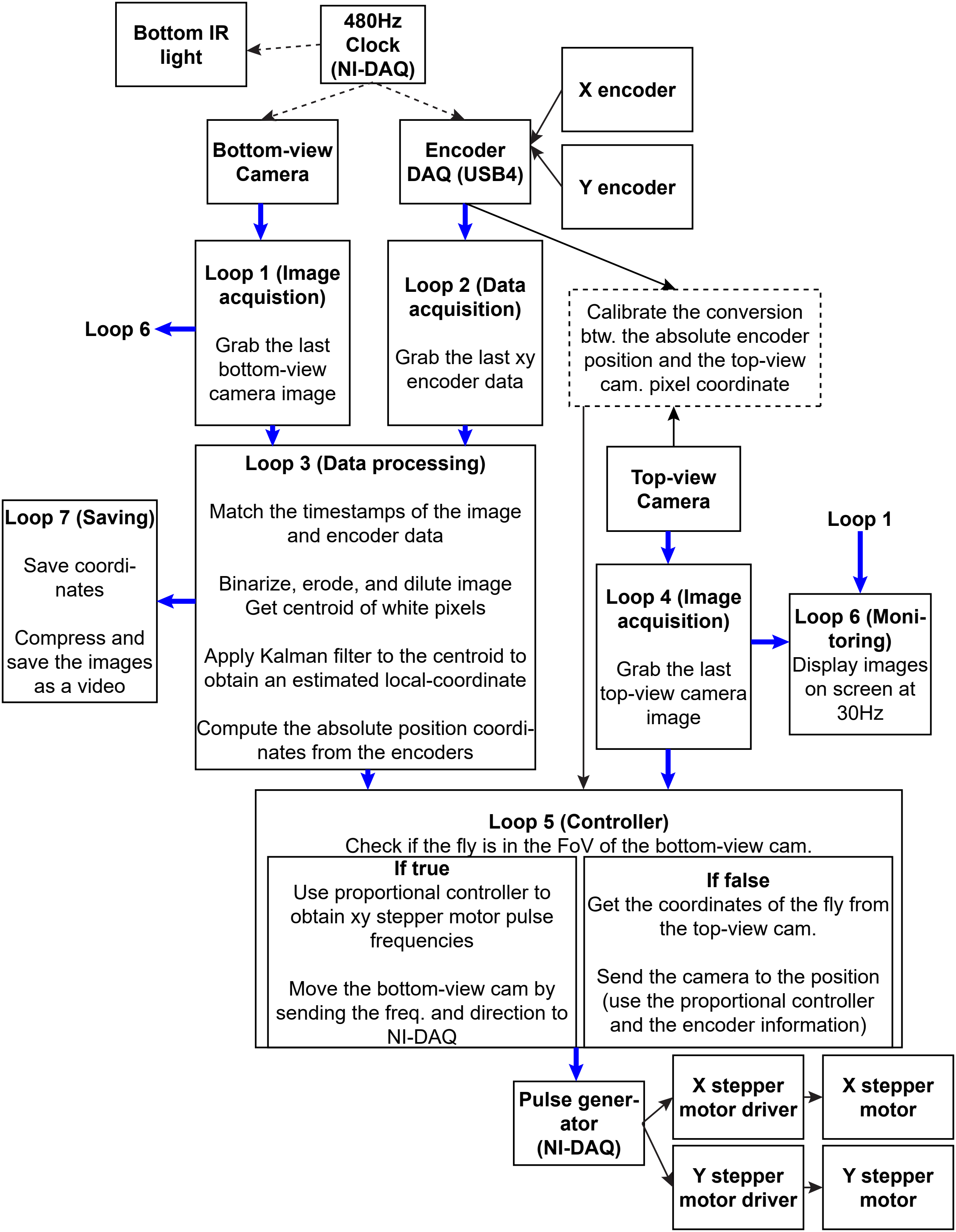
Software architecture of the gantry system. The boxes labeled as Loop are parallel loops continuously running on the main computer. The blue arrows indicate asynchronious data transfer between/to/from the loops. The data are transmitted out from each loop at each iteration. The calibration of the system (dotted box) is also done on the computer, but before the loops are initiated. Fail-safe mechanisms are not shown.

**Figure 2-S1.**
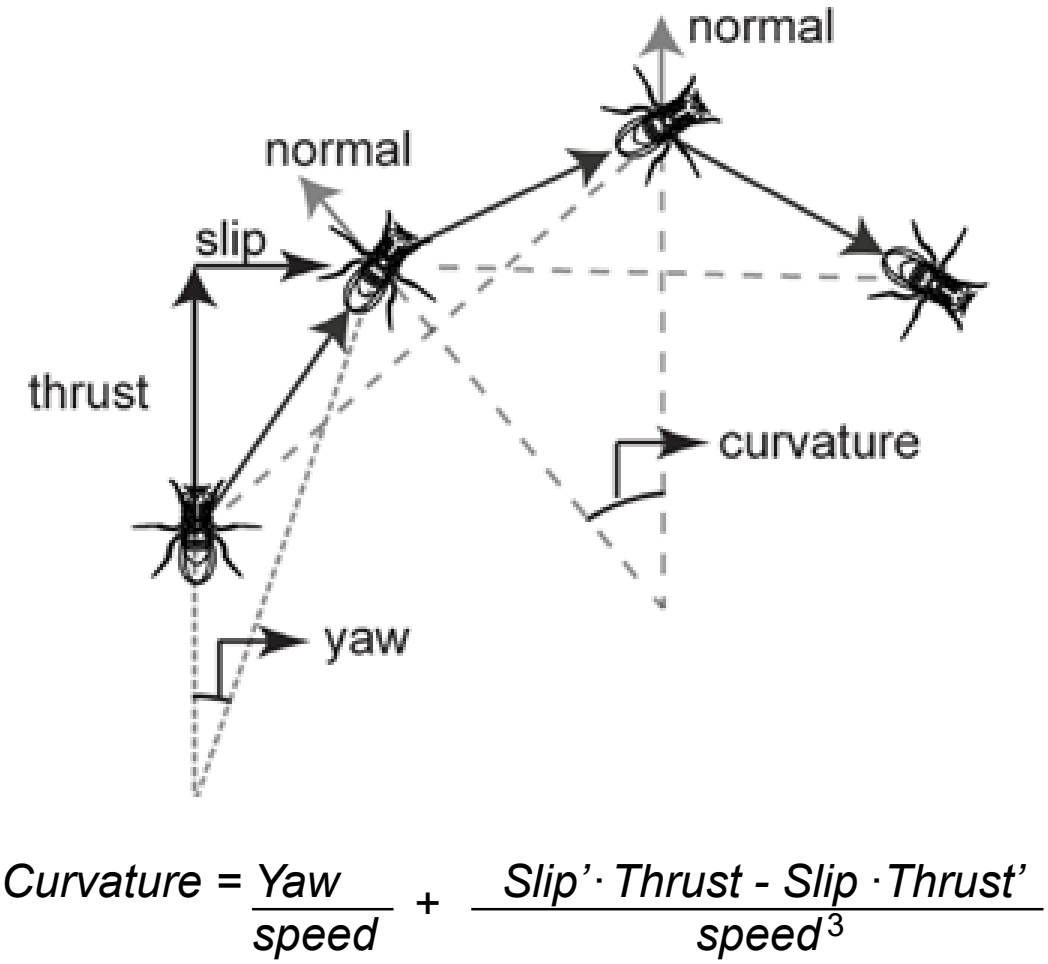
Turn decomposition into yaw and slip. Schematic of a fly at successive points along a turning path. The velocity of the COM (black arrows) is split into thrust, the component along the body axis, and slip, the component perpendicular to it. The direction of the velocity is the direction of travel (T). Yaw rate is the rotation of the body axis, the change in heading (H) (dH/dt);. The normal (grey arrows) is perpendicular to the path, and curvature is the change in the direction of travel per unit distance along the path. The equation below the schematic gives curvature in terms of yaw, slip and thrust.

**Figure 4-S1.**
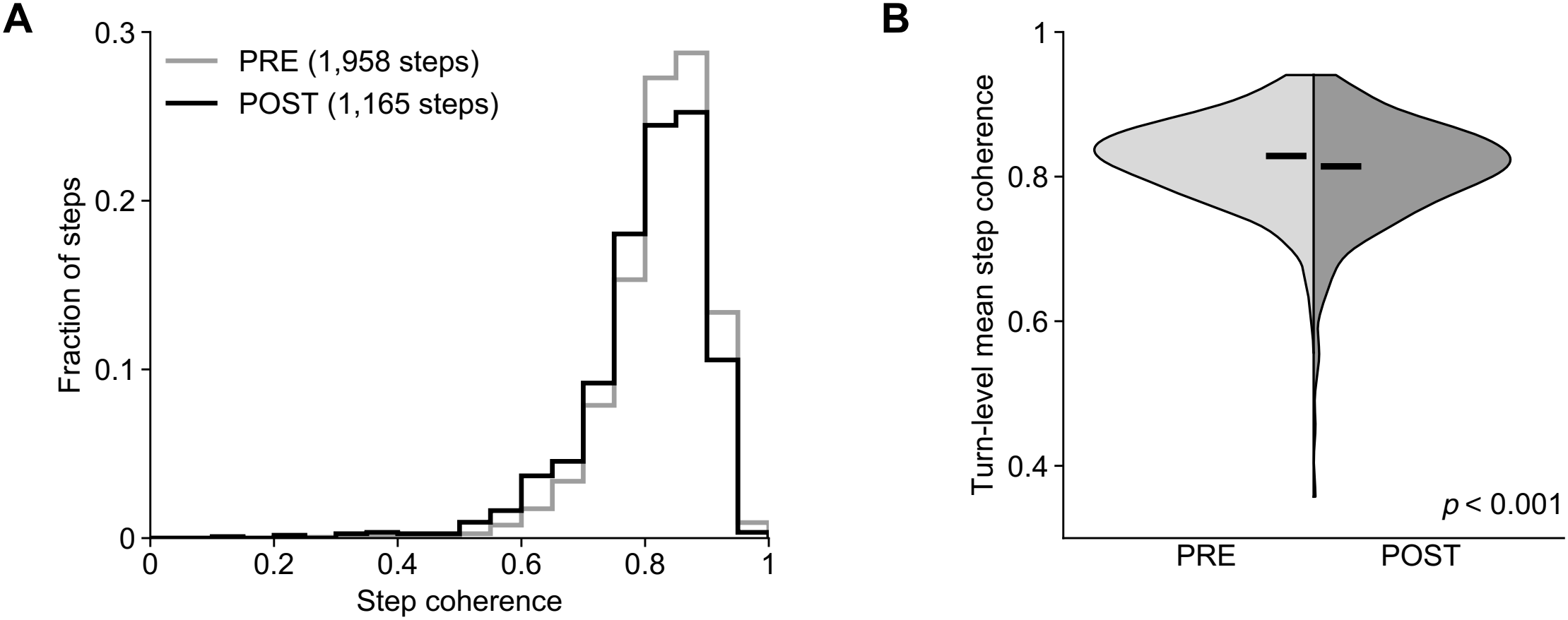
Small deviation from a tripod. Tripod coherence was computed as in Figure 4A: the phase of each leg’s fore-aft position was compared with an ideal tripod, so that 1 corresponds to a perfect tripod. Step coherence is the mean coherence over one stride (from one L1 touchdown to the next). PRE, strides in the 577 ms before turn onset; POST, strides during the turn. **A**. Fraction of steps in each coherence bin before (PRE, grey; 1,958 steps) and after (POST, black; 1,165 steps) turn onset (bin width 0.05). Most steps were highly coherent (median 0.84 PRE, 0.82 POST), and only a small number deviated from a tripod (coherence below 0.5 in 0.4% of PRE steps and 1.4% of POST steps). **B**. Split violin plot of turn-level mean step coherence for PRE (left) and POST (right); black bars mark the medians (PRE 0.83, POST 0.81). Coherence decreased slightly but significantly after turn onset paired Wilcoxon signed-rank test, *p* = 3.2 × 10^−5^).

